# Helping behaviour in pigs across two study sites: testing the effects of stress manipulation

**DOI:** 10.64898/2026.12.01.770514

**Authors:** Alvaro Lopez Caicoya, Marie Bordes, Kaleiah Schiller, Christian Manteuffel, Jean-Loup Rault, Liza R. Moscovice

## Abstract

A key question in the study of prosociality and helping behaviour is whether animals adjust their actions to the needs of others. We conducted a helping test with 238 pigs representing two different breeds at two research institutes. Each pig was trapped once in one of two compartments attached to its home pen, while the other remained empty. Only conspecifics in the pen could open the door to release it. Before being trapped, pigs were randomly assigned to a low-stress treatment, in which they were moved directly from the home pen to the compartment, or to a high-stress treatment, in which they spent 10 min in social isolation before entering the compartment. These treatments were not witnessed by potential helpers. Overall, pigs opened trapped-pig compartments more frequently than empty ones (82% versus 66%) and with shorter latencies. The high-stress treatment produced greater increases in salivary cortisol, but we found no evidence of corresponding increases in distress signalling or in the likelihood or speed of release. However, the rate of release was higher when the trapped pig had emitted a distress vocalisation within the preceding minute. Thus, vocal communication offers a promising focus for future research on helping behaviour across species.

## Introduction

Comparative research on prosocial behaviour can shed light on how animals respond to the needs and emotional states of others, and how the abilities underpinning these responses evolved [1,2]. In targeted helping, an individual provides assistance and care based on a cognitive appreciation of the specific needs or situation of a recipient [3]. Behaviours interpreted as helping have been reported in a broad range of taxa, both in captive and wild populations (see reviews [1–4]). These reports have sparked debate about what does and does not constitute targeted helping and how to interpret the evidence [2,4].

Following the framework proposed by Kopp et al. [2], we consider three criteria for targeted helping: i) the action produces a result that the recipient is trying to achieve, ii) the action is intended to bring about a result based on the helper’s assessment of the situation and/or the needs of the recipient, and iii) the action is performed voluntarily by the helper. One approach relevant to the second criterion is to examine whether potential helpers adjust their behaviour in response to a trapped conspecific’s distress when given the opportunity to release it. Studies have addressed this question through environmental and pharmacological manipulations. Comparisons of rodents trapped in water-filled vs. dry compartments suggest that more aversive conditions can promote release behaviour by helpers (rats: [5,6], mice: [7]). Pharmacological manipulation of a trapped conspecific’s anxiety also affected helping: anxiolytic treatment reduced helping (rats: [8], mice: [7]) whereas anxiogenic treatment accelerated opening during early trials but slowed it later (rats: [8]).

While pharmacological manipulations can alter a trapped animal’s affective state, they may also affect motor function [9,10] or distress vocalizations [11] in ways that could unintentionally influence responses of observers. Environmental manipulations, such as comparisons between water-filled (aversive to the trapped rodents) and dry compartments, also change the contextual cues available to potential helpers. Schwartz et al. [12] found that rats in a dry test arena preferred access to a water-filled compartment over a dry one even when neither contained a conspecific, challenging the interpretation of release behaviour as evidence of empathic motivation [6]. Such comparisons cannot distinguish responses to the trapped animal’s distress from responses to differences in the environment. An alternative approach is to manipulate stress before confinement, without potential helpers witnessing the preceding stressor, while keeping subsequent helping test conditions the same across treatments. Evidence from consolation research supports this approach, showing that prairie voles increased allogrooming towards familiar conspecifics following a stressor that the observers had not witnessed [13].

We used a similar approach to manipulate stress levels of pigs (*Sus scrofa domesticus*) in a helping paradigm. Pigs are well suited for quantifying stress intensity because established methods allow for the measurement of both distress vocalizations, which can be detected through automated acoustic monitoring under group-housing conditions [14], and salivary cortisol, a validated indicator of physiological stress responses in pigs [15]. Pigs show evidence for emotional contagion [16–19] and consolation [20,21]. Pigs also spontaneously open doors to release trapped group members, a behaviour that may constitute targeted helping. Release was associated with potential helpers’ visual attention to the trapped pig and with the distress signals that the trapped pig produced [22]. Building on this previous research, testing more than three times as many pigs, we experimentally manipulated stress before confinement through two different stress treatments given to pigs of two different breeds, housed at two research institutes. We assessed the effects of the stress treatments on changes in salivary cortisol and on the behavioural and vocal responses of trapped individuals. Potential helpers did not witness the stress manipulation and, once the pig was trapped, the release setup was the same in both treatments, requiring help from a group member to release the trapped pig back to the pen. We therefore aimed to clarify how the trapped pig’s stress and its observable expression related to helping behaviour.

We predicted that trapped pigs undergoing the high-stress treatment would show greater increases in salivary cortisol and more behavioural signs of distress than those undergoing the low-stress treatment, and that these pigs would also be more likely to be released and would be released sooner than the low-stress pigs. We also reassessed previously reported patterns of helping behaviour [22]. We predicted that pigs would be more likely to open a door, and would do so sooner, to release a trapped conspecific than to access an identical but empty control compartment. In addition, across stress treatments, we predicted that the occurrence of distress vocalizations and escape attempts by the trapped pig would be associated with an increased likelihood of release. At the individual helper level, we also tested whether group members would be more likely to open the door for the trapped pig if they were more proficient at opening the door and if they spent a greater proportion of time looking through the window into the compartment containing the trapped pig.

## Methods

### Animals and husbandry

The study was carried out at the Research Institute for Farm Animal Biology (FBN) in Dummerstorf, Germany, and at the Vetfarm of the University of Veterinary Medicine Vienna (VMU), Austria. At FBN, we tested German Landrace pigs born at the facility. At VMU we tested Large White x Pietrain crossbreeds born at the facility. At both institutes, piglets remained with their sow and littermates until weaning. The only other major rearing difference between pigs was that males at VMU were castrated at two weeks of age under anaesthesia and with analgesic treatment, while males at FBN remained intact. At 28 days of age, piglets were weaned and mixed into new social groups, by selecting five pigs from each of two different litters, resulting in groups of 10. Groups were sex balanced as much as possible depending on the sex composition of the originating litters, with up to a maximum of seven same sex individuals in a group (mean ± SD: 5.0 ± 0.8 females per group).

Across both sites, weaned pigs were housed in wooden pens measuring 3 x 4 m. Pens contained an automatic drinker, *ad libitum* feeder, heat lamp and hanging cotton rope as enrichment, with each item located in the same relative position in the pen, across institutes. Pigs also had access to a rubber chew toy. Individual pigs were identified by livestock spray markings on their backs that were regularly renewed. Deep bedding was cleaned daily, with hay used at FBN and fresh straw at VMU. Flooring differed between institutes. The FBN pens had heated concrete flooring throughout, whereas at VMU a 0.6 x 3 m section was slatted and the remainder consisted of heated concrete. In addition, only the FBN pens contained a sleeping mat.

### Experimental procedures

Pigs were tested in six different cohorts at each institute. Each cohort consisted of two social groups of 10 pigs each, for a total of n = 120 subjects per institute. The sample size was determined on the basis of an a priori power analysis conducted before data collection. One pig at VMU was euthanized because of illness during the familiarization period before the helping test began, resulting in a final sample of 239 pigs (FBN: n = 120; VMU: n = 119). Groups within a cohort were housed in two neighbouring pens in the same room. Pigs thus had olfactory and auditory but no visual contact with pigs from other groups. The rooms at both institutes were equipped with multiple video cameras to cover the whole testing area.

In a design modified from Moscovice et al. [22], two wooden 90 x 90 cm testing compartments were attached on opposite sides of each home pen (see Figure 1). Each compartment included a mesh-covered window (37 x 24 cm) and a metal handle attached to a door. Pigs could open the door from the home pen by applying approximately 1.1–1.5 kg force to lift the handle with their snout. Access to the compartment doors was blocked by a wooden cover, which was lifted during testing.

**Figure 1.**
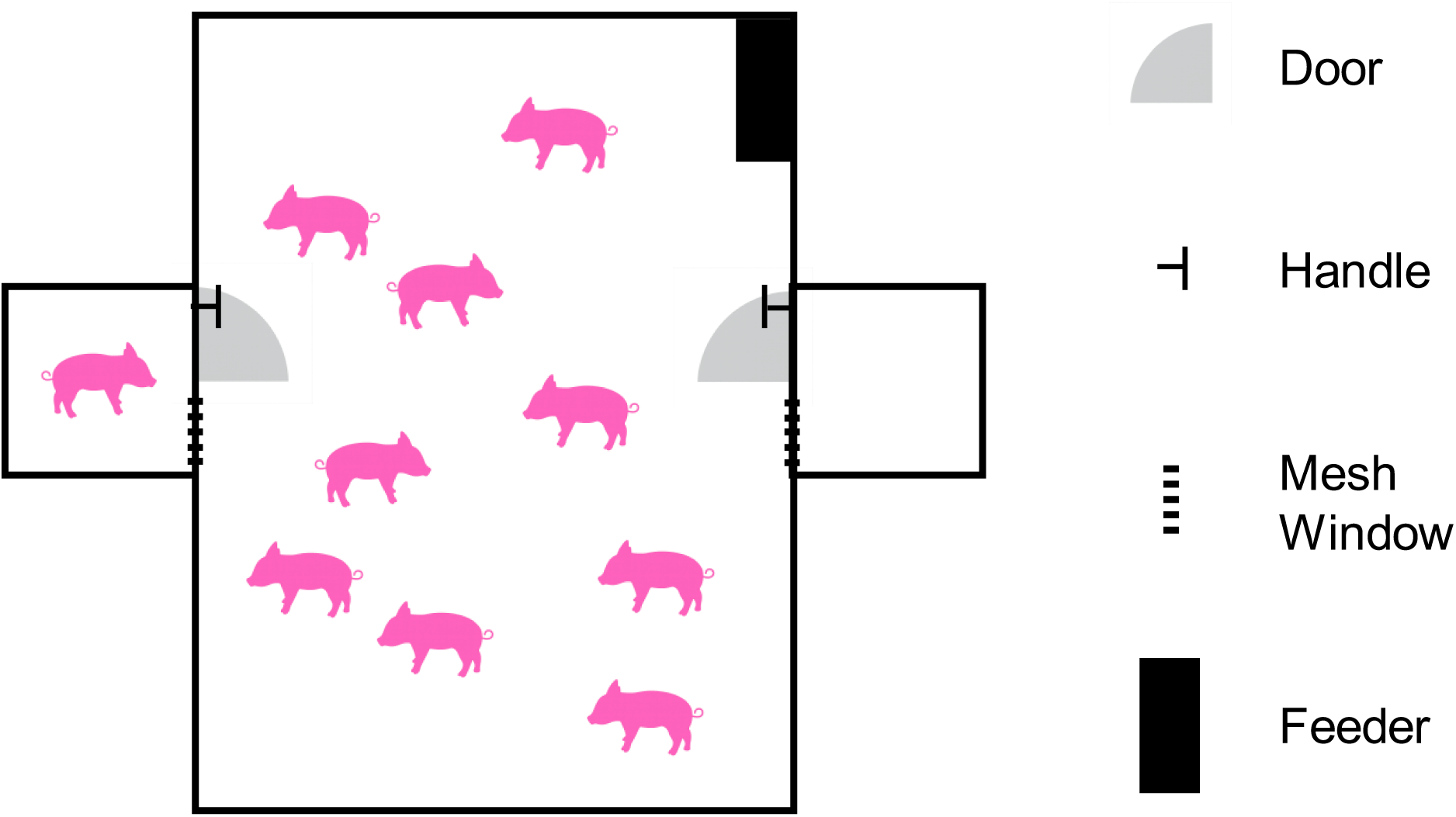
Diagram of the home pen with attached side compartments and doors. Access to doors was restricted outside of familiarization and testing periods.

Pigs were not disturbed during the first 4 days after weaning, while they acclimated to their new groups and home pens. Following that period, one experimenter and an assistant at FBN, and two experimenters at VMU, who would also conduct the entire experimental procedure, spent 30 min per day on three different days in the pigs’ pen. During habituation, the experimenters sat in the pen and, when pigs approached, attempted to gently pet their heads and backs. This allowed the pigs to habituate to experimenter presence thereby reducing potential stress associated with handling by unfamiliar people. After this period, at 39 days of age, pigs took part in a personality test (Kaleiah Schiller, unpublished data).

At 46 days of age, pigs began a five-day familiarization phase as described in Moscovice et al. [22]. Each group had 1 h per day to learn to open the doors by lifting the novel handles and to explore both compartments. When a door was opened, it remained open for two min to allow pigs to explore the compartment. At that point, any pigs still in compartments were led out and the door was then closed by an experimenter from outside the pen. Doors that remained unopened after five min were opened by an experimenter from outside the pen to redirect the pigs’ attention to the compartments. By the end of the familiarization phase, each pig had successfully opened a door at least once, demonstrating that all individuals were able to operate the mechanism before the helping tests.

### Helping test

Helping tests were carried out over five consecutive days, starting when the pigs were 53 days old. Before each pig was trapped, during a pre-testing phase, the pigs could freely explore and open the doors until no door had been opened for 10 min. This pre-test was intended to reduce spontaneous door-opening at the start of the helping trial. After the pre-test, the preselected pig underwent one of two stress treatments before being placed in the pre-determined compartment. In the high-stress treatment, the designated pig was first guided out of the home pen and into a novel wagon (100 x 41 x 100 cm). The pig was then wheeled into a novel room, where it remained in visual, olfactory and auditory isolation from other pigs inside the wagon for 10 min before being wheeled back to the vicinity of the pre-assigned compartment. In the low-stress treatment, the pig was also guided out of the home pen and into the novel wagon, but then immediately wheeled over to the pre-assigned compartment. As a result, the low-stress pig remained exposed to olfactory and auditory cues from other pigs while in the wagon. Once the wagon reached the pre-assigned compartment, the procedure was identical between the two treatments.

In both stress treatments, access to both compartment doors from the home pen was blocked with wooden covers for approximately two min before the trapped pig was placed in the compartment. The wagon door was opened facing the compartment and the pig was allowed to walk from the wagon into the compartment through an open side door outside of the pen. Once the trapped pig was in the compartment, the side door was closed, leaving the door into the home pen as the only possible escape route. Both researchers then moved out of sight of the pigs in the home pen before simultaneously approaching the two compartments and removing the covers from both doors and windows while standing outside the home pen, thereby beginning the trial. The trapped pigs were monitored remotely by cameras while in the wagon and in the compartment, and any pigs who showed extreme stress while trapped (repeated jumping and continuous screaming for more than two minutes) were released early and the trial was aborted. This occurred in only one trial at FBN, which was excluded from the analyses, leaving n = 238 completed trials across both institutes. While in the compartment, the trapped pig could maintain auditory, visual, olfactory and limited physical contact with group members through the mesh window. Each trial continued until either both doors had been opened by conspecifics or 15 min had elapsed, at which point a researcher opened the test-compartment door if a pig was still trapped.

Four pigs per cohort (two per group) were tested daily for five days, with pigs from the same group tested consecutively. Each pig was trapped only once. Within each group, pigs were randomly assigned to stress treatments and compartment sides (left or right), with one pig per treatment and one pig per side tested daily. The order of the two treatments and the location of the trapped compartment within each group and day were randomized. We randomly selected the group to be tested first on day one, and group testing order was alternated on subsequent days. Within each group, individual testing order, treatment assignment and compartment location were established before each test week and were not subsequently modified.

Behaviour was coded blind to the stress treatment using The Observer (version 15, Noldus, The Netherlands). During the helping trials, we recorded, for each potential helper, the time spent oriented towards the window of each compartment (within 10 cm and with the head oriented towards it) as a measure of social attention. When a door was opened, the identity of the opener and the latency to open each door were recorded. For each trapped pig, we also recorded escape attempts (rearing up with both front hooves against compartment walls).

The STREMODO algorithm for detecting stress vocalizations [14] was upgraded to run in real time on a sensor device equipped with an array of four MEMS microphones. The sensor was installed within the compartment, 1 m above the floor, and used differences in sound arrival times between microphones to estimate the direction of incoming sounds [23]. The sensor was configured to ignore acoustic events outside the compartment [24]. Audio was recorded in snippets of up to 60 s and simultaneously classified in 100 ms windows by a neural network trained to distinguish pig distress vocalizations from other calls and background noise [25]. To test whether recent distress vocalizations were associated with subsequent release, we used the STREMODO classifications to determine whether a distress vocalization had been detected in the preceding 60 s. For the analyses of vocalization rates, we defined acoustic events as runs of at least two consecutive 100 ms windows in which the signal level derived from the recorded volume and gain exceeded 80% of its mean for that audio file and counted each event with at least one positive STREMODO classification as one distress vocalization. Classification results were recorded alongside other parameters, such as relative volume, the audio file and the estimated direction of arrival. Technical difficulties, including a wiring error and a defective microphone array, and human error including incorrect sensor placement, precluded the collection of sensor data for a subset of trials. Data that could not be reliably recovered or corrected were excluded from the analysis, leaving a total sample of n = 99 analysable trials.

### Saliva collection and hormone measurement

We assessed the physiological response of trapped pigs by measuring salivary cortisol. Two samples were taken from each designated trapped pig: a pre-test sample, collected in the home pen before pre-testing for that trapped pig trial, and a post-test sample, collected 15 min after the pig was released (so approximately 17-40 min after the onset of the initial stressor, depending on the stress treatment and the duration of time that the pig was trapped). Samples were collected voluntarily with SalivaBio® Infant Swabs (Salimetrics, CA, USA), which the pigs had been previously habituated to chew on. At both institutes, samples were placed in polypropylene tubes on ice immediately after collection, and kept cool until being centrifuged (15 min, 2,000 × g, 4◦C). The eluent was stored at -70 °C. Samples from VMU were shipped on dry ice to the FBN. All samples were measured at the FBN using an ELISA kit for salivary cortisol (Demeditec Diagnostics® GmbH, Kiel, Germany) that has been previously validated in pigs [15].

### Statistical analyses

To investigate the likelihood of opening a door (yes vs no), we fitted a binomial generalized linear mixed model (GLMM) with separate two-way interactions between door identity (trapped pig vs empty) and 1) stress treatment (low-stress vs high-stress), 2) institute (FBN vs VMU), 3) trapped-compartment side (left vs right) and 4) sex of the trapped pig. We included a control predictor for within-group trial order and random effects for group (with random slopes for door identity within group to allow the contrast in openings between the trapped-pig and empty door to vary across groups) and trial. The overall odds ratio for opening the trapped pig vs empty door was calculated from estimated marginal means averaged equally across the levels of the other four factors.

For doors that were opened (353 door openings across 211 trials), we analysed log-transformed opening latencies using a linear mixed-effects model (LMM), with door identity (trapped pig vs empty), stress treatment, institute, trapped-compartment side, trapped pig sex and within-group trial order as fixed effects and a random intercept for trial. The initial model included the same two-way interactions as in the previous GLMM, but these interactions were not statistically significant so were removed from the final model.

To test whether the change in salivary cortisol differed between treatments we fitted an LMM to log-transformed cortisol with an interaction between stress treatment and sample phase (pre vs. post testing). We included institute, trapped pig sex, trapped-compartment side, time in the test compartment, within-group trial order and sampling time of day as control predictors, and included random effects for group (with a random slope for sampling phase within group), pig and date. The initial model also included a sample phase x institute interaction, which was removed from the final model because it was not statistically significant.

To assess whether the trapped pig’s distress behaviour was associated with stress treatment and changes in cortisol, we fitted separate negative-binomial GLMMs to model the counts of escape attempts and distress vocalizations. Both models included institute, trapped pig sex, trapped-compartment side and within-group trial order as control predictors, a random intercept for group, and time in the compartment as an offset. Models used data only from pigs with paired pre- and post-test cortisol samples (escape attempts: n = 205 trials; vocalizations: n = 88 trials). We also assessed the association between frequency of escape attempts and distress vocalization rates using a Pearson’s correlation test (n = 99 trials).

To examine whether helpers’ responses were sensitive to the expressions of need by the trapped pig, we fitted counting-process mixed-effects Cox models. These models analyse the time until an event occurs, while retaining observations in which the event does not occur. The event was defined as opening the trapped pig’s door by a conspecific, and trials without release by a conspecific were right-censored at the end of the trial (15 min). Escape attempts were analysed in the full dataset (238 trials; 196 releases). Distress vocalizations were analysed in the subset of trials with usable STREMODO audio (99 trials; 72 releases), with escape attempts included as an additional test predictor. Each behaviour was represented by a separate binary indicator, coded as 1 if that behaviour occurred within the preceding 60 s of the trial and 0 otherwise. Both models included stress treatment, institute, trapped pig sex, trapped-compartment side and within-group trial order as control predictors, with a random intercept for group. Following these analyses, we assessed the robustness of detected associations using a sensitivity analysis that excluded behavioural events occurring in the 5 s immediately preceding each time point. This guarded against reverse causation (trapped pig calls in reaction to an approaching helper).

To provide a baseline for interpreting door opening during the helping trials, we fitted a negative-binomial GLMM to door-opening counts per pig during the previous familiarization phase, with institute, sex, compartment side and session number as fixed effects and random intercepts for pig and group.

To test whether helpers’ social attention and door-opening proficiency predicted helping, we fitted a binomial GLMM with two observations per potential helper per trial, one for the trapped pig door and one for the empty door. For each door, the response was whether that potential helper opened it (yes vs no). Fixed effects included the proportion of time spent looking towards the corresponding window, door identity (trapped vs empty) and their interaction, plus the helper’s familiarization proficiency (total number of openings), controlling for institute, trapped-compartment side, potential helper sex and within-group trial order. We included random intercepts for helper, group and trial, and random slopes for door identity within helper and group. The initial model also included separate interactions of door identity with potential helper sex and familiarization proficiency, which were removed from the final model because they were not statistically significant.

All analyses were carried out in R (v4.6.1). Generalized and linear mixed models were fitted with lme4 [26] and lmerTest [27], negative binomial GLMMs were fitted with glmmTMB [28], and Cox mixed-effects models were fitted with coxme [29]. Estimated marginal means and pairwise contrasts were obtained with emmeans [30]. We assessed model fit using residual diagnostics with DHARMa [31] and performance [32]. We assessed each hypothesis using likelihood-ratio tests comparing the full model with a reduced model excluding the corresponding term or terms. Full and null model comparisons, and diagnostic outputs will be made available in a revised version of this preprint. Effects of predictors and their interactions were assessed using likelihood-ratio tests for GLMMs and Cox models, and F-tests for LMMs. Individual terms were interpreted only when the full–reduced comparison and the corresponding term-specific test were significant. Associations involving control predictors were interpreted as exploratory findings.

### Ethical note

All experimental work was conducted in accordance with the national legislation regulating animal research in each country and the study is reported in accordance with the ARRIVE guidelines. Work conducted at FBN was approved in accordance with the German Animal Welfare Act (German Animal Protection Law, §8 TierSchG) by the Committee for Animal Use and Care of the Agricultural Department of Mecklenburg-Western Pomerania (Permit No. LALLF 7221.3-1-002/24). Work conducted at VMU was authorized by the Austrian Federal Ministry of Education, Science and Research (approval number 2024-0.104.266).

## Results

### Helping test

Across the 238 completed helping trials, a group member released the trapped pig in 82% (196/238) of trials. Among the released pigs, median latency to release was 47.5 s (interquartile range (IQR) 15 - 151 s). Pigs also opened the empty compartment in 66% (157/238) of trials, with a median latency of 92 s (IQR 15 – 364 s) (see Figure 2). Pigs were more likely to open the door of the trapped pig compartment than that of the empty compartment (odds ratio (OR) = 5.1, z = 3.35, p < 0.001). This preference varied with trapped-compartment side (door identity x trapped-compartment side: χ²₁ = 11.57, p < 0.001). When the pig was trapped in the right compartment (which was also closer to the feeder), pigs were more likely to open the right door than the door of the empty left compartment (OR = 14.4, z = 3.99, p < 0.001). However, when the trapped pig occupied the left compartment, there was no evidence of pigs opening the left compartment more often than they opened the empty right compartment (OR = 1.8, z = 1.16, p = 0.244). The stress treatments did not influence the preference to open the trapped pig door (door identity x stress treatment: χ²₁ = 0.20, p = 0.653). There was a marginal difference between institutes in the interaction between institute and door identity (χ²₁ = 3.80, p = 0.051); pigs at both institutes opened the trapped pig door at similar rates, but FBN pigs also tended to open the empty door more often than VMU pigs (see Figure 2). The preference for opening the trapped pig compartment over the empty compartment differed based on the trapped pig’s sex (door identity x trapped pig sex: χ²₁ = 5.94, p = 0.015), with females being more likely to be released than males (OR = 3.15, z = 2.02, p = 0.043). Among the 353 door openings (196 to the trapped pig compartment and 157 to the empty compartment), the latency to open a door was significantly shorter for the compartment of the trapped pig compared to the empty compartment (F(1, 192.51) = 8.25, p = 0.005). Within this subset of trials, latencies did not differ based on trapped pig sex (F(1, 188.29) = 0.65, p = 0.420) or the side of the trapped compartment (F(1, 188.51) = 2.46, p = 0.118).

**Figure 2.**
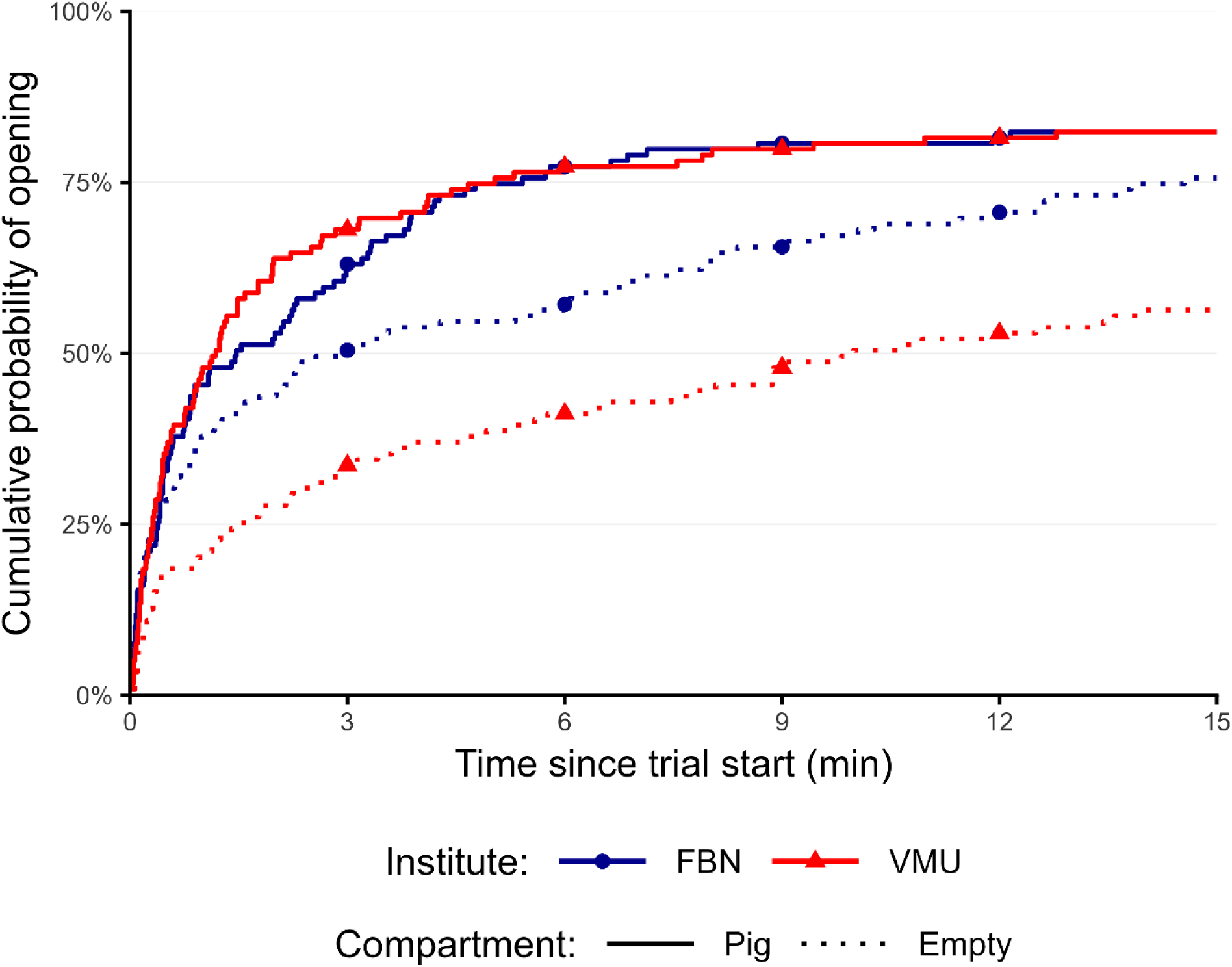
Cumulative probability of pigs opening the door to a trapped pig (“Pig”, solid lines) versus an empty compartment (“Empty”, dotted lines) over the 15-minute duration of the trials (N = 238). Data are separated by institute (FBN blue lines and VMU red lines).

### Effects of the stress treatment on trapped pigs

The results of the physiological data suggest that the different stress treatments produced the intended physiological effects. Salivary cortisol rose more steeply from pre- to post-test samples under high- compared to low-stress treatments (stress treatment x sample phase: F(1, 184.26) = 9.35, p = 0.003; n = 205 pigs; see Figure 3). Pre-test concentrations were equal across treatments (t(276) = 0.25, p = 0.81), whereas post-test concentrations were higher under the high-stress treatment (t(277) = 3.69, p < 0.001). Cortisol concentrations were lower in VMU pigs than in FBN pigs, in both pre- and post-tests (F(1, 25.65) = 117.22, p < 0.001).

**Figure 3.**
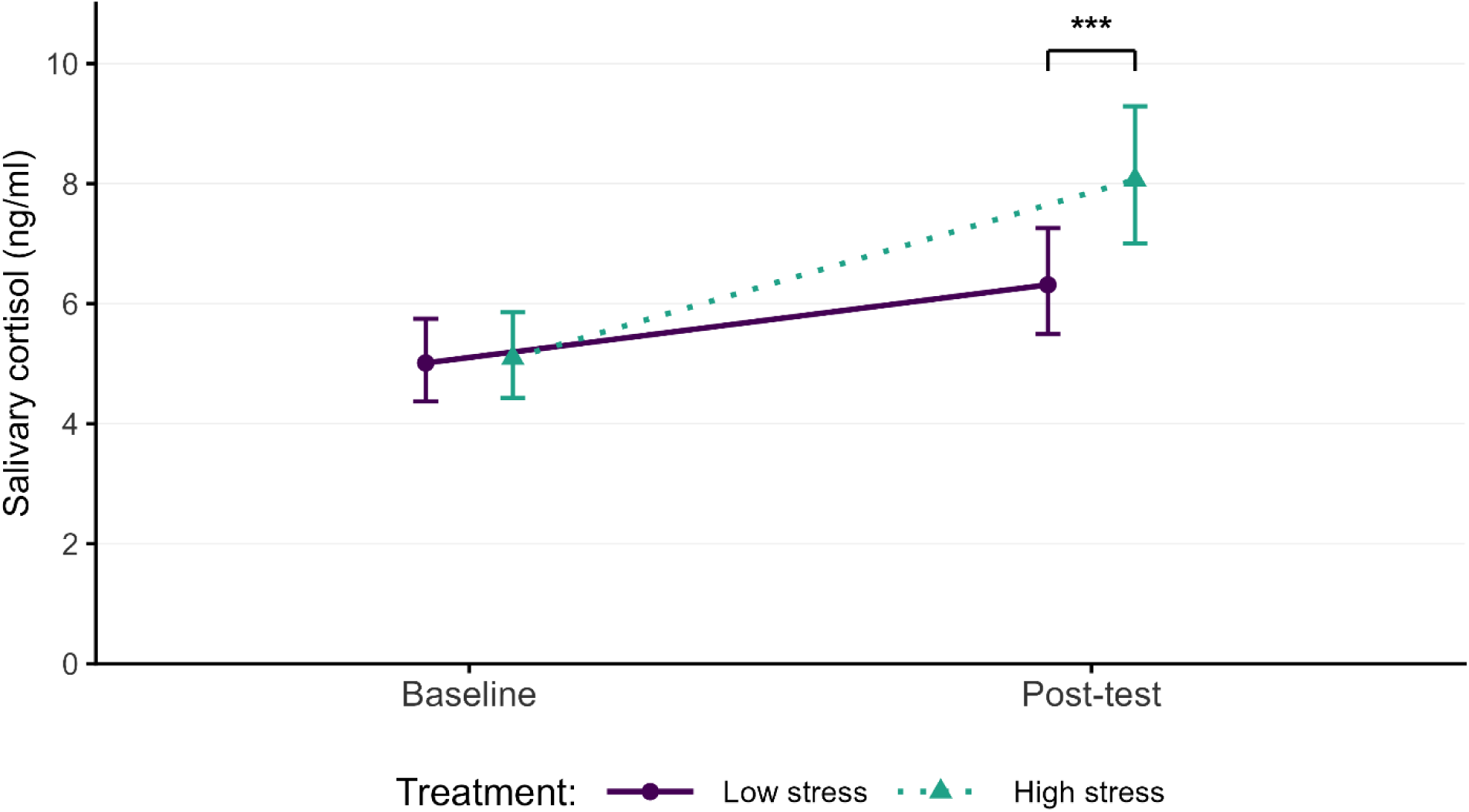
Salivary cortisol concentrations at baseline and post-test in the low and high-stress treatments. Points show back-transformed estimated marginal means from the linear mixed model; error bars indicate 95% confidence intervals. Asterisks indicate the between-treatment contrast at post-test (t(277) = 3.69, p < 0.001).

However, escape-attempt rates showed no clear relationship with either stress treatment or changes in cortisol in a joint likelihood-ratio test (χ²₂ = 1.37, p = 0.503). Pigs with greater proportional increases in cortisol emitted distress calls at lower rates (χ²₁ = 5.02, p = 0.025), but distress-call rates did not differ significantly between stress treatments after accounting for cortisol change (χ²₁ = 2.08, p = 0.15). Escape-attempt and distress-vocalization rates were not significantly correlated (Pearson’s r = −0.12, p = 0.238).

### Distress signals and latency to release

In the subset of helping trials with usable STREMODO audio (99 trapped pigs), the rate of release was higher during periods when trapped pigs emitted a distress vocalization within the preceding 60 s (hazard ratio (HR) = 2.26, χ²₁ = 9.69, p = 0.0019; Figure 4). This association persisted in a separate sensitivity model with a 5 s buffer (HR = 1.88, χ²₁ = 4.94, p = 0.026), reducing the possibility that it reflected only calls immediately preceding or during release. In the full sample, recent escape attempts were not associated with release (HR = 0.99, χ²₁ = 0.002, p = 0.965). Females had a higher rate of release than males (HR = 1.4, z = 2.27, p = 0.023), while neither stress treatment (HR = 0.98, z = −0.14, p = 0.890) nor institute (HR = 1.07, z = 0.31, p = 0.760) influenced release.

**Figure 4.**
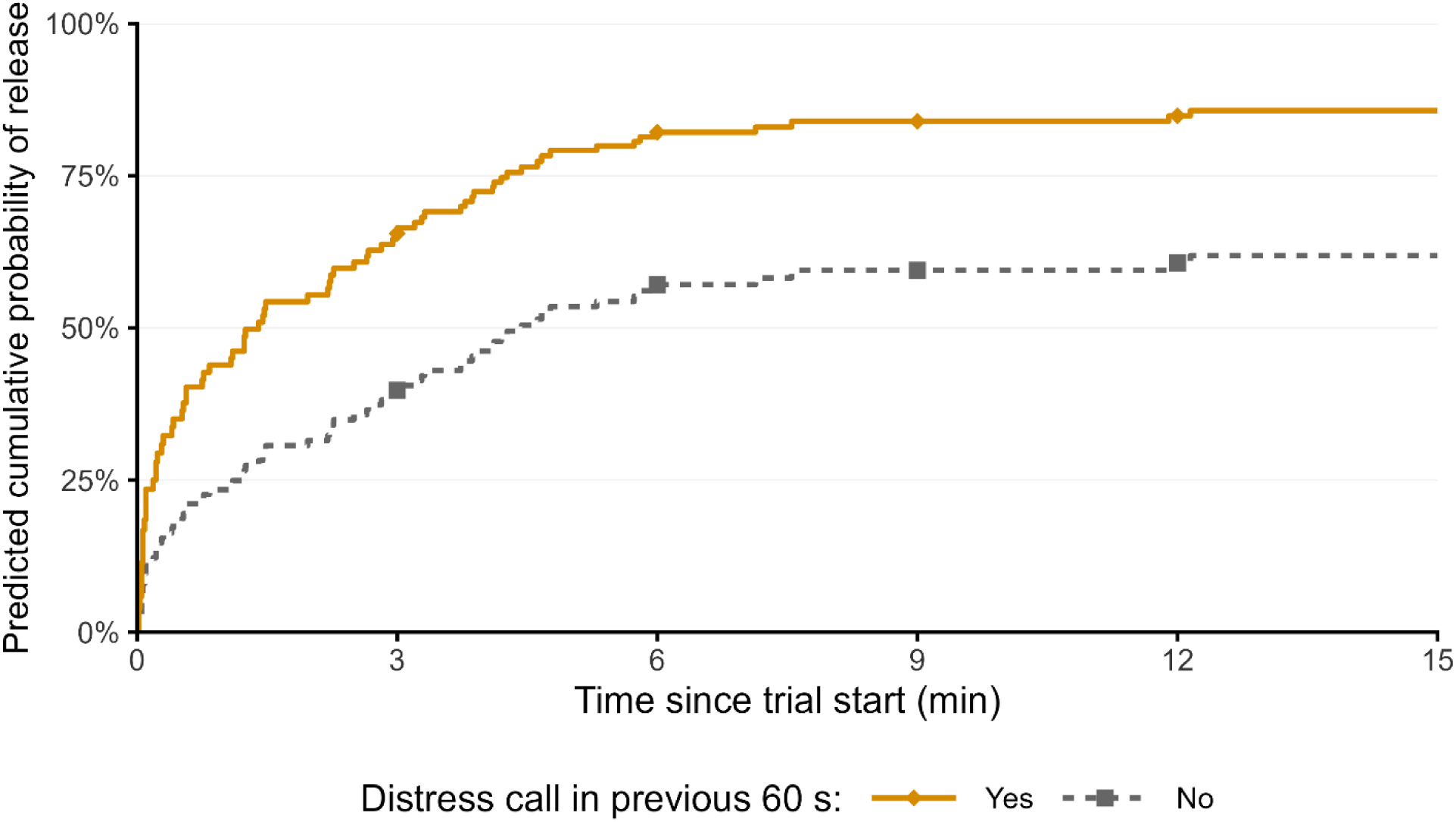
Predicted cumulative probability of release according to the trapped pig’s distress vocalizations. The orange curve shows the model’s prediction if, throughout the trial, a distress call has occurred within the preceding 60 s; the grey curve shows the prediction if no distress calls occur.

### Door opening proficiency and social attention

During the familiarization phase, pigs opened fewer doors at VMU than at FBN (χ²₁ = 6.63, p = 0.010) and opening frequency decreased across sessions (χ²₁ = 109.55, p < 0.001). There was no evidence of an effect of sex (χ²₁ = 0.01, p = 0.918) or compartment side on door-opening (χ²₁ = 2.38, p = 0.123).

Potential helpers who opened doors more often during familiarization were more likely to open a door during the helping test (χ²₁ = 28.02, p < 0.001), but we found no evidence that the association differed between trapped pig and empty compartments (door identity x familiarization proficiency: χ²₁ = 0.18, p = 0.668). Potential helpers were recorded looking towards the pig compartment window at least once in 49.8% of observations (1063/2133), compared with 32.6% (695/2133) for the empty compartment window. However, the relationship between time spent looking towards the window and the odds of opening the corresponding door did not differ between the trapped pig and empty compartments (door identity x proportion of time spent looking towards the window: χ²₁ = 0.11, p = 0.745).

## Discussion

Our findings extend previous evidence consistent with targeted helping in pigs [22], drawing on data from two research institutes including n = 238 pigs from two different breeds. Although the high-stress treatment did not increase the likelihood or speed of release, recent distress vocalizations predicted a higher rate of release by conspecifics. By testing a broad and diverse sample, we were able to address concerns regarding the generalizability of findings from animal studies that often rely on small samples from a single research site [33,34].

Pigs were more likely to open the compartment containing the trapped pig (82% of trials) than the empty compartment (66%, Figure 2). These results are consistent with previous research with a smaller sample size at the FBN, which reported almost identical proportions of opening doors for trapped pigs (85%) and for empty compartments (68%) [22]. Interestingly, the pigs at FBN had higher pre- and post-test cortisol concentrations and opened doors more frequently during the familiarization phase compared to VMU pigs. During helping trials, they also tended to open the empty compartment more often than did VMU pigs, whereas release rates for trapped pigs were very similar across facilities. Thus, despite differences in cortisol levels and general door opening behaviour, the patterns of helping behaviour remained consistent and appear to be robust across breeds and institutes.

Our main aim was to test whether potential helpers would adjust their behaviour to the needs signalled by a trapped group member. We exposed pigs to one of two stress treatments prior to confinement while maintaining a consistent test environment for potential helpers. Previous work has shown that differences in the test environment can bias the responses of potential helpers, making it harder to interpret door opening as evidence of helping behaviour [12]. We expected pigs in the high-stress treatment to signal a more urgent need for release and therefore to be released more frequently and more quickly. We confirmed a greater increase in cortisol concentrations from pre- to post-test in pigs undergoing the high-stress treatment, suggesting that our treatment worked as intended from a physiological perspective. However, behavioural responses of trapped pigs did not correspond with physiological responses in the way that we had expected. Escape attempts and distress calls were not correlated with each other, and were not related to treatment. Contrary to our prediction, distress calls while trapped were associated with lower cortisol reactivity. However, the rate of release was higher when a trapped pig had made a distress vocalization within the preceding minute.

The high-stress treatment produced a greater increase in cortisol, but distress behaviour did not correlate as expected with either treatment or changes in cortisol. One possible explanation for this mismatch lies in the timing of the test. In the high-stress treatment, the distress induced by prior isolation may have begun to decrease for some pigs when they entered the compartments and could re-establish sensory contact with their group. Pigs in the low-stress treatment entered the compartment shortly after being placed alone in the novel wagon, and for some pigs, their initial behaviour may have reflected that recent stressful experience. Therefore, it is possible that behavioural responses during the initial period of being trapped were more similar across the two treatments than expected. As saliva samples were taken only before testing and 15 minutes after release, it was not possible to determine whether physiological recovery began while pigs were still trapped in the compartment. The negative association between distress-call rates and cortisol reactivity contrasts with the findings of the study by Moscovice et al. [22], which reported that greater increases in cortisol were associated with higher rates of distress signals by the pigs, as measured by a combination of vocalizations and escape attempts. The shorter median release latency observed in the present study in comparison with the previous one (47.5 s versus 132 s) resulted in fewer opportunities to observe distress vocalizations and escape attempts. This might have made individual differences in these behaviours more difficult to detect.

The release rate was more than twice as high when the trapped pig had produced a distress vocalization in the preceding 60 seconds. This result extends previous findings in pigs [22] and is consistent with evidence linking distress vocalizations to helping responses in a case study in dolphins [35] and in a playback study in birds [36]. Begging vocalizations have also been linked to helping in rats [37]. Together, these findings suggest that vocalizations from individuals in need can increase helping behaviour and may act as solicitations for help. Although escape attempts are robust indicators of negative emotional states in pigs across breeds [17,38], they did not appear to influence helping behaviour in the present study. Distress vocalizations may have been detected and recognized from anywhere in the home pen, whereas recognition of escape attempts required direct observation at the right angle through the mesh window. We found no evidence that the association between looking towards a window and opening the corresponding door differed between the trapped pig and empty compartments. Previous studies in pigs have shown responses consistent with emotional contagion in situations where conspecifics could not see pigs in distress, but could perceive their distress calls and odour [18]. Moscovice et al. [22] found that the proportion of time spent looking towards the trapped pig compartment window predicted helping but did not examine whether there was a similar relationship between window looking and opening of the empty compartment. As this was not evaluated, it remains unclear whether this result specifically reflected attention paid to the trapped pig or partly reflected the potential helper’s proximity to the door-opening mechanism, which was next to the window.

Pigs that opened doors more frequently during familiarization were more likely to open a door during testing, with no evidence that this association differed between the trapped pig door and the empty door. This suggests that individual differences in the ability or willingness to engage with the door mechanism contributed to opening the doors of both trapped-pig and empty compartments. Moscovice et al. [22] also found that pigs that opened doors more frequently during familiarization were more likely to release a trapped group member, although it was not tested whether familiarization openings also predicted opening the empty door. Importantly, because only the first opener could release the trapped pig in each trial, the absence of an opening by a particular group member does not necessarily indicate unwillingness to help.

Furthermore, although we did not make predictions regarding sex effects in helping behaviour, we found that trapped females were released more frequently and more quickly than males. With a smaller sample size, Moscovice et al. [22] found no evidence that the sex of the trapped pig predicted its release by group members. Comparisons with other helping research are limited because the majority of rodent helping studies use same-sex animals (e.g. [5,8,12]). In a helping study of prairie voles that included mixed-sex pairs, same-sex pairs had a higher release frequency, but there was no evidence that females specifically were helped more than males [39]. In another study in rats with same-sex pairs, trapped females emitted a higher proportion of distress calls than trapped males [40]. Beyond helping paradigms, sex differences in the receipt of affiliative care have also been reported in other mammals. For example, in Tonkean macaques, females received more consolation behaviour than males [41], while female baboons received more grooming than males [42]. Another exploratory finding was that the preference for opening the compartment containing a trapped pig over the empty compartment was stronger when the trapped pig was in the right compartment, which in this study was closer to the feeder. However, no side bias was observed in door-opening behaviour during the earlier familiarization phase. One possible explanation is that proximity to the feeder increased the time potential helpers spent near the right-hand compartment, thereby increasing their opportunities to detect and respond to the trapped pig. Door opening became less frequent across familiarization sessions, and each pre-test ended only after the pigs had gone 10 min without opening either door. By then, pigs had resumed their usual activities in the pen, likely making feeder proximity more relevant during helping trials compared to familiarization.

Our results are consistent with targeted helping as defined by Kopp et al. [2]. Trapped pigs’ behavioural signs of distress and increased salivary cortisol suggest that the situation was aversive, consistent with a motivation to rejoin the group. The preference to open the trapped pig compartment and the association between recent distress calls and release also suggest that door opening was influenced by the needs of the trapped individual. Pigs opened the doors voluntarily, allowing the trapped pigs to return to the group. However, there are also alternative explanations to explain the helper’s behaviour that remain possible. For example, the vocalizations of the trapped pig may have attracted conspecifics to its compartment. Through this local enhancement, pigs may have opened the door without the intention of freeing the trapped pig [43,44]. Other common objections to interpreting door opening as helping in release paradigms do not fully apply to this study. As the potential helpers were in the company of other group members, the explanation that they were eager to interact with the trapped pig is less plausible [12]. Moreover, a parallel study found no association between social preferences and door openings in these pigs [45]. Although pigs in this group testing design had more space to utilize and more enrichment available than typical in other helping experiments, we cannot entirely rule out the possibility that pigs opened doors to stop aversive sounds [1]. To test whether distress calls alone attract pigs to the compartment and increase door opening, future playback experiments could compare how often pigs approach and open a compartment when distress vocalizations or acoustically matched control sounds are played from it. Furthermore, it may be possible to compare situations where the pigs learn that opening a door stops potentially aversive sounds vs. situations where the sounds stop regardless of the pigs’ actions, and to assess whether this affects door opening rates.

In conclusion, the results here are compatible with targeted helping, although alternative explanations remain possible. The greater cortisol increases under the high-stress treatment were not accompanied by the expected increases in distress signalling or release rates, highlighting the importance of distinguishing between physiological responses of individuals in distress and behavioural signals that potential helpers can perceive. Furthermore, in a large dataset, trapped females were released more frequently than males, suggesting that greater attention should be paid to the sex of the individuals in need in helping studies. Vocal communication offers a promising focus for future experiments investigating how signals from the individual in distress contribute to helping behaviour across species.

## Acknowledgements

We would like to express special thanks to Birgit Sobczak for her invaluable support throughout the data collection process at the FBN. We thank the management and staff at the FBN pig experimental facility and Vetfarm Medau for their cooperation. We are also grateful to Christian Haberl, Michael Seehaus and Dirk Haslinger for building the experimental set-ups; to Justice Yebuah, Janina Weißenborn and Fabiana De Angelis for their assistance with the experiments at Vetfarm Medau; and to Sarah Jachan, Luise Frenz, Yee Ooi and Janina Weißenborn for their help with video analysis.

## Funding

This study was funded by the DFG (MO 4011/3-1) and the Austrian Science Fund (FWF; project I 6488-B).

## Data and code availability

The analysis datasets and R code will be deposited in a public repository and linked in a revised version of this preprint

## Notes

### Competing Interest Statement

The authors have declared no competing interest.

